# Integrative small RNA and transcriptomic profiling of formalin-fixed paraffin-embedded kidney biopsies from a lupus nephritis inception cohort reveals diagnostic and prognostic microRNA signatures

**DOI:** 10.64898/2026.12.13.773255

**Authors:** Alexandria J. Shumway, Antonio Arias, Valerie Gartner, Shruti Saxena Beem, Matthew Schaner, Vimal K. Derebail, Caroline Poulton, Susan Hogan, Manish Saha, Keisha Gibson, J. Charles Jennette, Ronald J. Falk, Praveen Sethupathy, Terrence S. Furey, Saira Z. Sheikh, Shehzad Z. Sheikh

## Abstract

**Background:** Lupus nephritis (LN) is a severe complication of systemic lupus erythematosus (SLE), and current clinical and histologic tools do not reliably predict progression to kidney failure. MicroRNAs (miRNAs) are stable in archival formalin-fixed paraffin-embedded (FFPE) tissue, yet the miRNA landscape of the LN kidney remains largely uncharacterized because most studies have relied on blood or urine.

**Methods:** We performed paired small RNA sequencing (smRNA-seq) and RNA sequencing on 125 FFPE kidney biopsies (94 LN from the Glomerular Disease Collaborative Network inception cohort with prospective follow-up, and 31 healthy donor controls). Differential expression was tested with DESeq2, discrimination with a cross-validated held-out miRNA score, miR-21-5p target relationships by regression against RNA-seq, and renal outcomes with Firth logistic regression.

**Results:** Twenty-two miRNAs were differentially expressed between LN and control kidney, 17 shared by proliferative (class III/IV) and membranous (class V) LN. A held-out miRNA score separated LN from control (AUC 0.998 vs 0.495 with permuted labels). In contrast, few miRNAs differed between histologic classes (miR-146b-5p, miR-155-5p, miR-150-5p), and these differences persisted after adjustment for chronicity index, baseline creatinine, or % sclerotic glomeruli. miR-21-5p was induced 5.3-fold, ranked fifth in abundance, and was co-expressed with most LN-associated miRNAs; 101 of its predicted targets were reduced in LN, spanning TGF-β and EMT signaling (*TGFBR1*, *TGFBR3*, *THBS1*, *STAT3*), and MAPK signaling (*IL6R, DUSP16, DUSP8, MAP2K3*). Higher miR-125b-5p at diagnosis was associated with composite renal progression (OR 2.02 per SD, 95% CI 1.28-3.38), with a similar estimate after adjustment for chronicity index and baseline creatinine (OR 2.01).

**Conclusions:** Integrative smRNA-seq and RNA-seq of archival diagnostic biopsies define a kidney miRNA signature of LN, nominate miR-21-5p as a candidate hub regulator of inflammatory and fibrotic programs, and identify miR-125b-5p as a candidate prognostic marker. Clinical FFPE archives can therefore support molecular stratification in LN.

## Introduction

Systemic lupus erythematosus (SLE) is a chronic, clinically heterogeneous autoimmune disease, and lupus nephritis (LN) is among its most common and life-threatening complications. Despite advances in immunosuppressive therapy, 10–30% of patients with LN progress to end-stage renal disease (1). The kidney biopsy remains the reference standard for diagnosis, and the ISN/RPS classification of glomerular lesions guides induction therapy (2). Yet histologic class, activity and chronicity indices, and conventional laboratory measures such as proteinuria and serum creatinine predict the course of an individual patient poorly. Patients with the same histologic class can follow very different trajectories, and those destined to lose kidney function are often recognized only after irreversible damage has accrued.

Molecular stratification has transformed diagnosis and treatment in oncology but has yet to come of age in lupus. Single-cell transcriptomics from the Accelerating Medicines Partnership has mapped the immune landscape of the LN kidney, revealing local B-cell activation, stepwise monocyte differentiation and a pervasive interferon response (3). These studies rely on freshly procured tissue, however, and are not easily scaled to the long-term outcome data needed to test prognostic hypotheses. In contrast, pathology departments hold large archives of formalin-fixed paraffin-embedded (FFPE) diagnostic biopsies, many linked to years of clinical follow-up. These archives remain an underused resource for molecular discovery because formalin fixation fragments and chemically modifies messenger RNA.

MicroRNAs (miRNAs) are particularly well suited to archival tissue. These ~22-nucleotide non-coding RNAs guide the Argonaute-containing RNA-induced silencing complex (RISC) to complementary sites in target transcripts, most often in the 3′ untranslated region, and repress translation or promote mRNA decay. A single miRNA can tune the expression of hundreds of genes, so miRNAs act as integrators of cellular state. Their short length and protection within Argonaute complexes make them resistant to degradation, and miRNA profiles from FFPE material correlate closely with matched frozen tissue (4,5). In SLE, miRNAs regulate pathways central to disease. miR-146a restrains type I interferon signaling by targeting IRF5 and STAT1, and its reduced expression tracks with disease activity (6). miR-125a and miR-125b govern regulatory and effector T-cell programs (7,8), and miR-21 drives fibrosis in experimental kidney injury (9).

The miRNA landscape of the LN kidney itself remains poorly characterized. Most studies have measured miRNAs in serum, plasma or urinary exosomes, nominating candidates such as miR-146a, miR-21, miR-150, miR-29c and miR-135b as markers of activity, fibrosis or treatment response (1,10–19). These studies have generally been small and cross-sectional, have used targeted panels, and have rarely included validation cohorts. As a result, the candidates overlap little between reports. Tissue studies are fewer still: microarray or qPCR analyses of small biopsy series have yielded discordant results, ranging from 66 differentially expressed miRNAs in class II LN to no differences at all (20–22). No miRNA-based biomarker has been clinically validated to predict flare, treatment response or progression to chronic kidney disease. Blood and urine are attractive for noninvasive monitoring, but they integrate signals from many tissues and do not show which miRNAs act within the injured kidney.

To address this gap, we established the Multi-Omic iNtegrated Analysis of Lupus (MONA Lupus) project leveraging the Glomerular Disease Collaborative Network (GDCN). The GDCN has followed more than 3,500 patients with lupus. Of these, 858 are enrolled in an LN inception cohort with prospective collection of biospecimens along with clinical course and renal outcomes from the time of the diagnostic biopsy. Anchoring molecular profiling to biopsies taken at diagnosis, before years of treatment have modified the tissue, allows baseline molecular features to be related to outcomes that unfold later. Here, we performed paired small RNA sequencing (smRNA-seq) and RNA sequencing (RNA-seq) on 125 archival FFPE kidney biopsies from this cohort and matched controls. We asked four questions: whether kidney miRNA profiles distinguish LN from control tissue, whether they differ among histologic classes, which miRNAs are positioned to regulate the inflammatory and fibrotic programs seen in the LN transcriptome, and whether miRNA expression at diagnosis is associated with long-term renal progression.

## Materials and Methods

### Patient Population and Sample Acquisition

We analyzed formalin-fixed, paraffin-embedded (FFPE) kidney tissues from (n = 95) patients with lupus nephritis (LN) from the GDCN inception cohort and (n = 31) control samples from pre-transplant kidney biopsies of healthy donors. Controls were matched to cases based on age (+/-10 years), sex, and race. LN biopsies were classified into pure class III & IV (LN 3&4), class V (LN 5), or mixed lesion (ML). One LN sample was excluded from further analysis due to smRNA-sequencing quality (and 6 were removed from RNA-sequencing). Further sample information is provided in Table 1 and 2. LN classification was determined by ISN/RPS criteria as outlined in Bajema et al. (23).

**Table 1.**
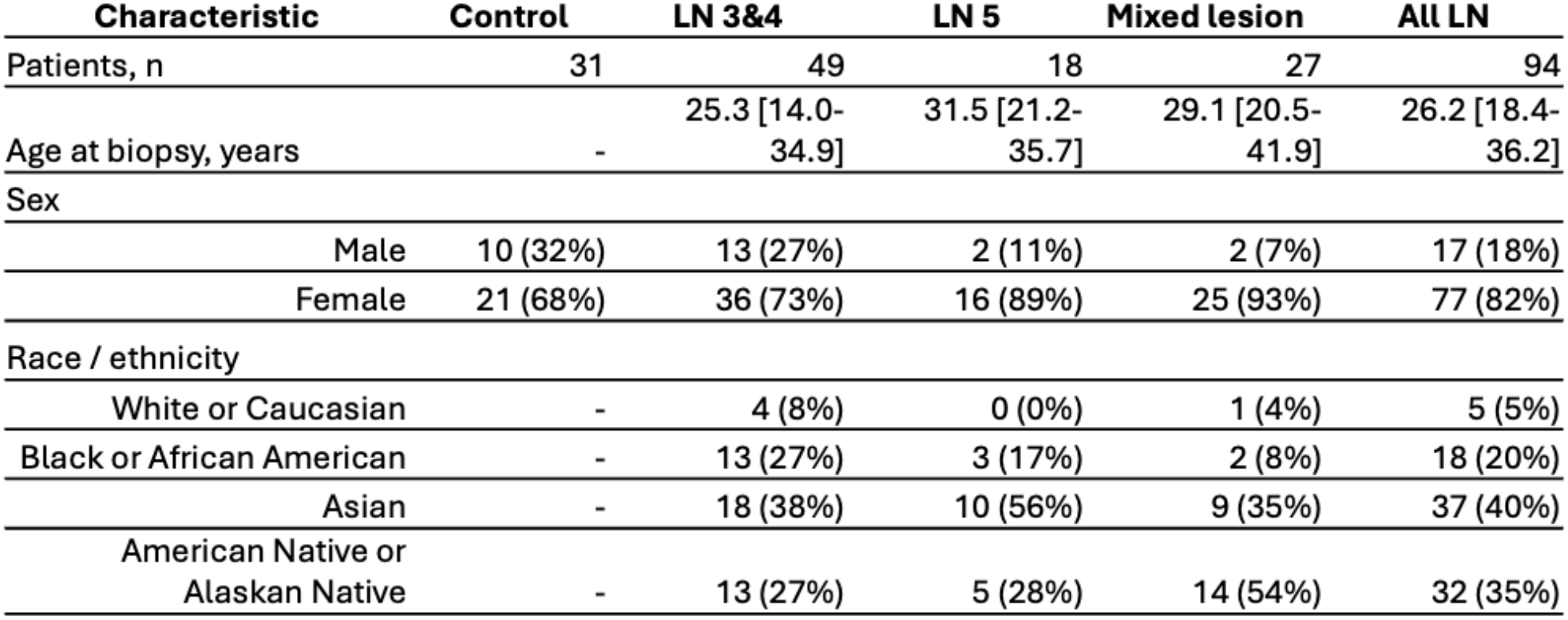
Patient demographics and LN features of small RNA-seq cohort.

| **Characteristic** | **Control** | **LN 3&4** | **LN 5** | **Mixed lesion** | **All LN** |
|---|---|---|---|---|---|
| Patients, n | 31 | 49 | 18 | 27 | 94 |
| Age at biopsy, years | - | 25.3 [14.0-34.9] | 31.5 [21.2-35.7] | 29.1 [20.5-41.9] | 26.2 [18.4-36.2] |
| Sex |  |  |  |  |  |
| Male | 10 (32%) | 13 (27%) | 2 (11%) | 2 (7%) | 17 (18%) |
| Female | 21 (68%) | 36 (73%) | 16 (89%) | 25 (93%) | 77 (82%) |
| Race / ethnicity |  |  |  |  |  |
| White or Caucasian | - | 4 (8%) | 0 (0%) | 1 (4%) | 5 (5%) |
| Black or African American | - | 13 (27%) | 3 (17%) | 2 (8%) | 18 (20%) |
| Asian | - | 18 (38%) | 10 (56%) | 9 (35%) | 37 (40%) |
| American Native or Alaskan Native | - | 13 (27%) | 5 (28%) | 14 (54%) | 32 (35%) |

**Table 2.** Patient demographics and LN features of RNA-seq cohort.

| **Characteristic** | **LN cohort, N = 95**<sup>*1*</sup> |
|---|---|
| **Sex** |  |
| Female | 78 (82%) |
| Male | 17 (18%) |
| **Sequencing batch** |  |
| B1 | 49 (52%) |
| U | 46 (48%) |
| **LN classification group** |  |
| Class III/IV | 50 (53%) |
| Class V | 18 (19%) |
| Mixed proliferative/membranous | 27 (28%) |

### Small RNA Library Preparation and Sequencing

RNA was isolated from FFPE kidney tissue using the Applied Biosystems MagMAX FFPE DNA/RNA Ultra Kit (Cat# A31881). RNA concentration was measured by Qubit, and integrity was assessed by DV200. Small RNA libraries were prepared by the UNC High Throughput Sequencing Facility (HTSF) and sequenced (single-end, 1×50 bp) on an Illumina HiSeq 4000. All samples were sequenced in a single batch. Read quality was assessed using FastQC. MiRDeep2 (24) was used for read trimming, miRNA annotation, and quantification. Only human miRNAs classified as reliable by miRDeep2 (score > 2) were retained.

### RNA Library Preparation and Sequencing

Total RNA was isolated from FFPE tissue as described above. Purification was performed using the KingFisher magnetic-bead system. Sequencing libraries were then prepared by HTSF using the Illumina Total RNA (Ribo-Zero Gold) protocol and sequenced (paired-end, 2×50 bp) on an Illumina NovaSeq 6000. Salmon (25) was then used to quantify transcripts. Samples with low transcript counts or low transcript integrity numbers (TIN) were excluded.

MiRhub (26) analysis was performed as described in Baran-Gale et al. (2013). In short, miRhub scans input gene lists for miRNA binding sites defined by TargetScan v5.2 (27). The gene list was generated from LN vs control samples and miRNA-gene scores were generated based on values like seed sequence strength and conservation. A Monte Carlo simulation was used to repeat this analysis using lists of random genes to generate an empirical p-value for each miRNA, calculating if the gene-miRNA pairing was more likely than chance. For each predicted target detected in RNA-seq (≥ 10 counts in ≥ 5 LN samples), VST expression was regressed on z-scored VST counts of the miRNA with sex as a covariate, using a one-sided test for a negative slope (p-values were BH-adjusted).

Ensembl IDs were mapped to gene symbols using org.Hs.eg.db. GO BP enrichment (clusterProfiler) (28) was performed for the predicted targets of the miRNA, using genes detected in RNA-seq as the background.

### Differential Expression and Analysis

RNA-seq and smRNA-seq were analyzed for differential expression using DESeq2 (29) (design: ~ Sex + LN phenotype), with the Wald test used for hypothesis testing when comparing 2 groups. miRNAs with baseMean < 5 were removed and p-values were adjusted using Benjamini-Hochberg (BH). Sex was removed using limma:removeBatchEffect (30) while protecting LN vs control. Euclidean sample distances were then clustered, for visualization only.

Significantly differentially expressed miRNAs were determined by the parameters: baseMean > 500, |log2 fold change| > 0.75 and adjusted p < 0.05. The comparisons performed were LN overall vs control, each LN class and pooled grouping vs control, and six within-class comparisons (with a looser 1.5-fold cutoff). To show significant miRNAs across these comparisons, UpSet plots were used.

Variance-stabilizing transformation (blind) was used for PCA (prcomp) (31), sample-distance clustering, correlation, and prediction analyses. VST was recomputed separately for LN-only analyses and for any individual subset in the class comparisons. To evaluate if LN-class differences were driven by kidney damage, DESeq2 was also refitted within the disease biopsies to adjust for chronicity index, baseline serum creatinine, or % sclerotic glomeruli. Group differences were tested by DESeq2 on raw counts, and DESeq2-normalized counts were displayed for Fig 2 box-plot comparisons and VST values for Fig 3 box plots.

### Predictive and Association Analyses

To discriminate LN from controls, DE miRNAs were held out using 10 repeats of stratified 5-fold cross validation. For each training fold, DESeq2 (~Sex + LN Phenotype) selected up to 25 miRNAs with the parameters: adjusted pval < 0.05, |log2FC| > 0.75, baseMean > 500. Samples that were held out were normalized with size factors from the training fold (and z-scored with the means and SD from the training fold), and the score was the mean z-score weighted by the sign of each miRNA’s training log2FC. The AUC was computed on the pooled held-out scores of each repeat and averaged across repeats. A Pearson correlation was used to find concordance of log2FC vs control between LN 3&4 and other classes.

Associations between miRNA expression and renal progression were assessed in LN biopsies with Firth logistic regression (unadjusted and adjusted for chronicity and baseline creatinine), with OR expressed per SD of z-scored VST counts and p-values were BH-adjusted across the 22 miRNAs within each model.. The eight miRNAs with the lowest unadjusted p-values were shown. Renal progression was defined as ESRD (from years from biopsy to ESRD), chronic dialysis, kidney transplant, and the doubling of serum creatinine. Within LN biopsies, 22 DE miRNAs from LN vs control were tested across all clinical variables. Linear regression was used for continuous and ordinal variables, and binary traits were analyzed using logistic regression (miRNAs z-scores, p-values were adjusted using BH within each variable). Any variable with less than 15 values or less than 5 samples in a group was excluded. Co-expression of miR-21-5p was limited to LN biopsies and assessed by Spearman correlation (BH-adjusted).

### Statistics

R software version 4.5.0 was used for these data analyses using DESeq2 (29), dplyr (32), tidyr (33), limma (34), pheatmap (35), ggrepel (36), clusterProfiler (28), pROC (37), logistf (38), ggplot2 (39), and patchwork (40). All statistical tests used are detailed in the figure legends. P < 0.05 was considered statistically significant. Unless otherwise noted, boxplots show median and IQR, and ORs and β are shown with 95% CIs.

### Study approval

Patient samples and clinical data were acquired under IRB-approved protocols (97-0523 (GDCN) and 19-2676 (MONA Lupus)). In accordance with the relevant IRB, written informed consent or waiver of consent was obtained prior to initiation of the study. All participants are identified by a study number unrelated to their protected health information.

## Results

### Kidney miRNA profiles distinguish lupus nephritis from control

To define a comprehensive miRNA signature of lupus nephritis, we implemented and applied the bioinformatic analysis pipeline miRDeep2 to profile 95 LN biopsies (LN 3&4, n = 50, LN 5, n = 18, and ML, n = 27) and 31 control samples. Subsequent to the implementation of this pipeline, we removed one outlier sample (group: LN3&4) based on sequencing depth (<250k reads cutoff). The demographics of the patients whose samples remained for further analysis are provided in Table 1 (n = 125; LN 3&4, n =49, LN 5, n = 18, ML, n= 27, control, n= 31).

Principal component analysis (PCA) of the miRNA profiles across all 125 samples showed a strong stratification by disease status along the first principal component (LN vs control) (Figure 1A). Separation of LN vs control was also seen within each class comparison (Supplemental Figure 2A-F), and the result was maintained when considering additional stratification according to sex, race, chronicity index & activity index (Supplemental Figure 1A-D). Next, to identify differentially expressed miRNAs in LN vs controls, we performed analysis with DESeq2. The analysis revealed 22 differentially expressed miRNAs (17 upregulated and 5 downregulated) with LN relative to the corresponding control samples (baseMean > 500, |log2FC| >0.75, padj <0.05) (Figure 1B).

**Figure 1.**
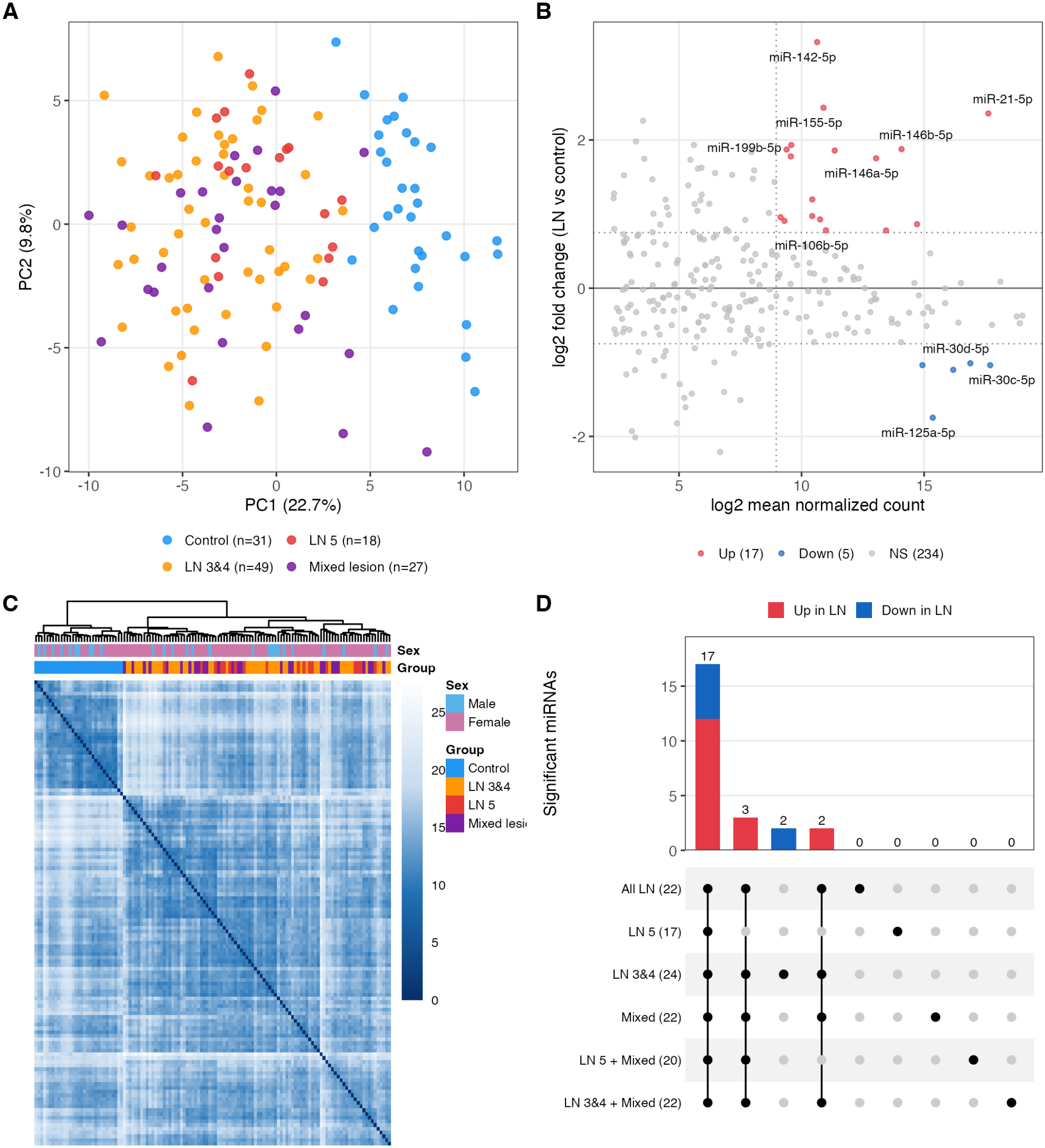
Kidney miRNA profiles distinguish lupus nephritis from control. **(A)** PCA of global miRNA expression (VST); each point is one biopsy. PC1 and PC2 explain 22.7% and 9.8% of the variance. **(B)** MA plot of up and downregulated miRNAs with a baseMean > 500, log2FC > |0.75|, and adj pval of 0.05. The top 10 DE miRNAs are labeled. **(C)** Unsupervised hierarchical clustering of the Euclidean distances among all (n = 125) samples was calculated based on VST normalized counts. LN and control samples are indicated by blue and orange, red, or purple boxes, respectively. Other covariates are represented as the colors indicated by the legend. **(D)** Upset plot depicting the differentially significant miRNAs between each LN classification compared to control samples and combinations of classifications with mixed lesion compared to controls (LN 5 + mixed lesion and LN 3 & 4 + mixed lesion).

Several of the top miRNAs including miR-142-5p, miR-155-5p, and miR-21-5p, have fold changes that exceed two in LN (Figure 1B). Unsupervised hierarchical clustering of samples distances after removing sex maintained this stratification (Figure 1C), and an UpSet plot of the significant miRNAs for every LN grouping vs control shows how these changes overlap across groupings (Figure 1D).

### Class 5 lupus nephritis shows a muted inflammatory miRNA response within a largely common signature

Despite pronounced differences between LN and control kidneys, miRNA profiles were largely shared across LN classes, with few changes specific to class 5. Of the six comparisons among LN 3&4, LN 5, and ML, four yielded differentially expressed miRNAs (baseMean > 500, |log2FC| > 0.58, BH-adjusted p < 0.05; Figure 2A–B). Compared with other LN (LN 3&4 + ML), LN 5 had lower miR-146b-5p (log2FC −0.72, padj = 0.020) and miR-155-5p (−0.87, padj = 0.020), and miR-150-5p was higher in ML than in other LN (+1.06, padj = 0.006); LN 3&4 vs other LN and ML vs LN 3&4 yielded none. All three miRNAs were higher in every LN class than in control (Figures 1B, 1D, and 2C).The class differences persisted after adjustment for chronicity index, baseline creatinine or percent sclerotic glomeruli (miR-146b-5p, LN 5 vs LN 3&4 + ML; miR-155-5p and miR-150-5p, ML vs LN 3&4 + LN 5; all covariate-adjusted p < 0.05; Supplementary Table 1), with effect sizes attenuated by 8–31% across adjustments (miR-146b-5p, 8–31%; miR-155-5p, 17–26%; miR-150-5p, 11–18%), with no change in direction.

**Figure 2.**
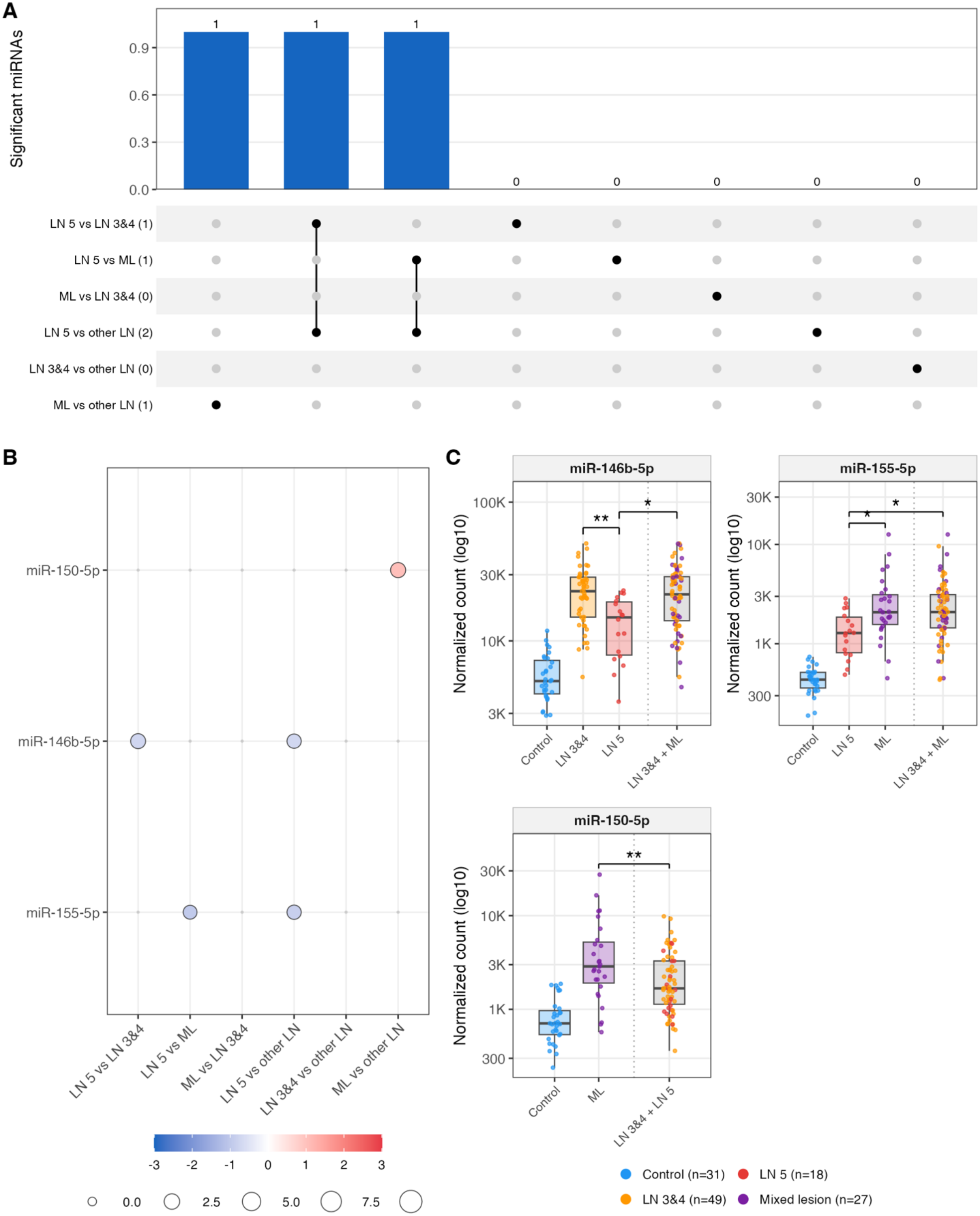
Most miRNA changes are shared across LN classes, with a few LN 5-specific differences. **(A)** UpSet plot of DE miRNAs in six LN class comparisons: LN 5 vs LN 3&4, LN 5 vs ML, ML vs LN 3&4, and each classes vs the other two pooled (LN 5, LN 3&4, and ML vs other LN). A positive log2 fold change indicates a higher expression in the first named group. A miRNA was called significant if baseMean > 500, |log2 fold change| > 0.58 (≈1.5-fold) and Benjamini– Hochberg adjusted p < 0.05 (DESeq2, design ~ Sex + group). **(B)** Dot plot of the 3 significant miRNAs in the between class comparisons. The larger the dot indicates –log10 adjusted p and the color scale indicates directionality (red = higher in the first group, blue = lower). **(C)** DESeq2 normalized counts (log10 scale) of miR-146b-5p, miR-155-5p, and miR-150-5p in control (n = 31), LN 5 (n = 18), ML (n = 27), combined LN 3 & 4 and ML (n = 76), or combined LN 3 & 4 and LN 5 (n = 67) biopsies. Boxes show the median and interquartile range, whiskers extend to 1.5 × IQR, and each point is one biopsy. * adjusted p < 0.05, ** < 0.01, *** < 0.001.

### A compact miRNA signature identifies lupus nephritis but does not resolve histologic class

We next tested whether the altered miRNAs could classify LN vs control in held-out samples. With miRNA selection and scaling confined to the training folds, the resulting DE-miRNA score clearly separated LN from control samples (AUC 0.998, vs 0.495 with permuted labels; Figure 3A). All classes had highly concordant log2 fold changes compared to the control (r = 0.98 for LN 5 and for ML vs LN 3&4; Figure 3B). The top miRNAs differed from the control in all three LN classes, with little separation among the classes themselves (Figure 3C), showcasing that the miRNA signal reflects the presence of LN rather than specific histologic class.

**Figure 3.**
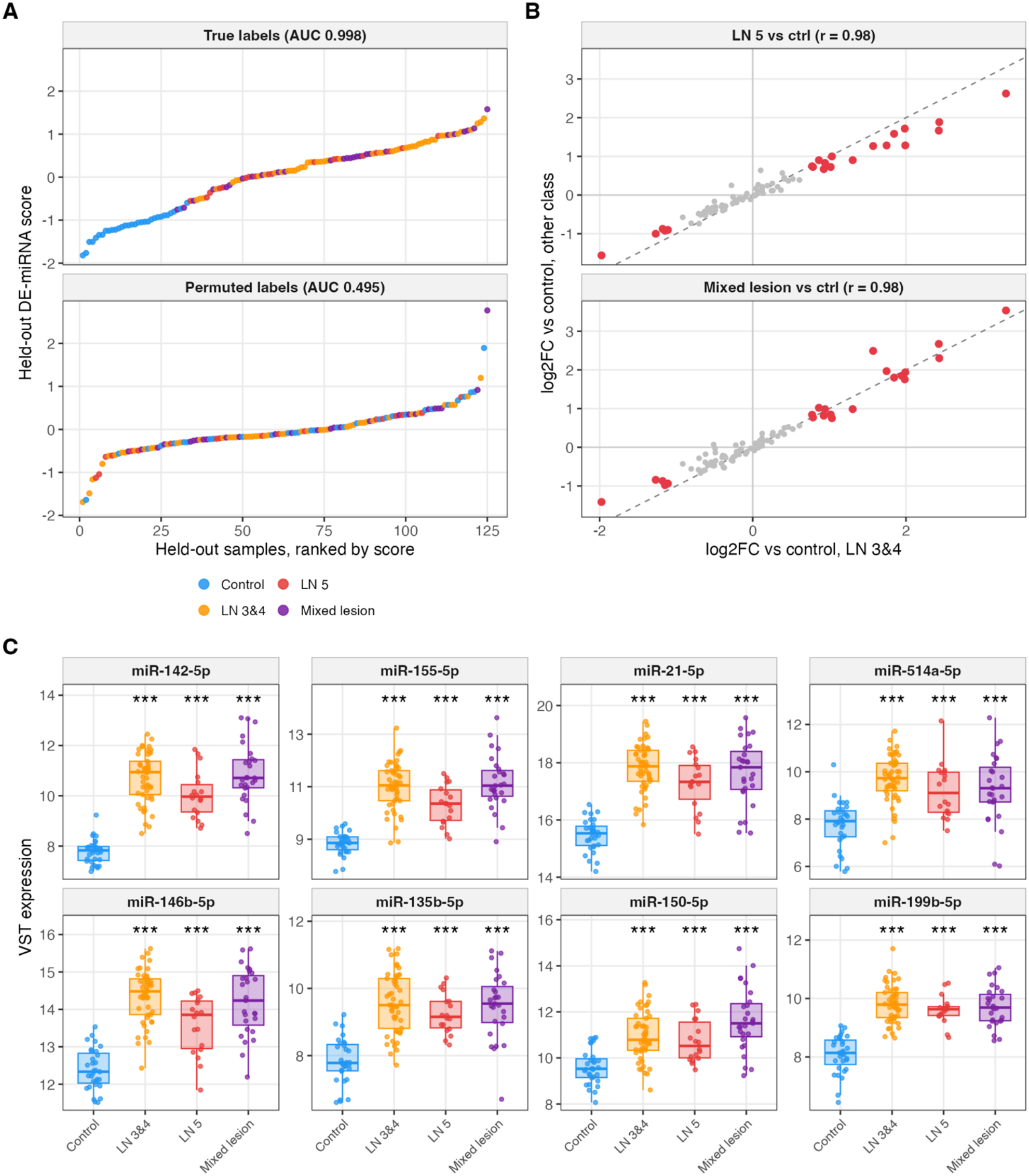
miRNAs distinguish LN from control, with little separation among LN classes. (**A**) Held-out score summarizing miRNAs selected by differential expression within each training fold, for LN vs control. Differential expression, normalization and scaling were performed on training samples only (5-fold cross-validation; repeat 1 shown). Held-out AUC was 0.998 (2.5-97.5% range 0.997-0.999 over 10 repeats) with true labels and 0.495 (0.332-0.636 over 20 permutations) with permuted labels. (**B**) Concordance of log2 fold changes vs control between LN 3&4 (x-axis) and LN 5 (top) or ML (bottom) for miRNAs with baseMean > 500. Red points are the 22 miRNAs differentially expressed in LN vs control and grey points are all other miRNAs (r is the Pearson correlation across plotted miRNAs). (**C**) Variance-stabilized (VST) expression of eight differentially expressed miRNAs with the largest absolute log2FC (LN vs control) in control (n = 31), LN 3&4 (n = 49), LN 5 (n = 18), and mixed lesion (n = 27) biopsies. Box plots show the median and IQR, and points represent individual samples.

### miR-21-5p anchors a co-regulated miRNA network that targets TGF-β, metabolic, and remodeling pathways

miR-21-5p stood out among the 22 differentially expressed miRNAs: it was one of the most abundant miRNAs in LN biopsies and was elevated 5.3-fold over controls (Figure 4A). It was positively correlated with 16/21 of the other candidate miRNAs within LN biopsies (Spearman ρ = 0.7-0.9). The other five miRNAs are negatively correlated with miR-21-5p, specifically miR-30c-5p, miR-204-5p, miR-125a-5p, miR-30d-5p, and miR-125b-5p (ρ = −0.45-−0.73) (Figure 4B). To understand the physiologic relevance of higher renal miR-21-5p in LN, we characterized its predicted targets utilizing the miRNA target site enrichment tool, miRhub (26), which uses TargetScan(27) as the target prediction engine. Using matched RNA-seq samples (Table 2), the top DE genes (baseMean > 500, |log2FC| > 0.75, and padj < 0.05) (additional analysis located in Supplemental Figure 3) from LN and control comparisons were used in the prediction tool. We found that 101 downregulated genes in LN are predicted miR-21-5p targets, of which 42 are shown and grouped into four functions: TGF-β, EMT, and vascular development; cytokine and MAPK signaling; cell death and proliferation; and metabolism and metabolite transport (Figure 4C). Functional themes among all 101 predicted miR-21-5p targets were determined using GO biological process (BH q < 0.05) as shown in Supplementary Table 2 and Supplemental Figure 4A. Predicted targets were found to be collectively lower in LN than other expressed genes and GO BP analysis showed enrichment for TGF-β response, EMT, vascular development, and energy metabolism.

**Figure 4.**
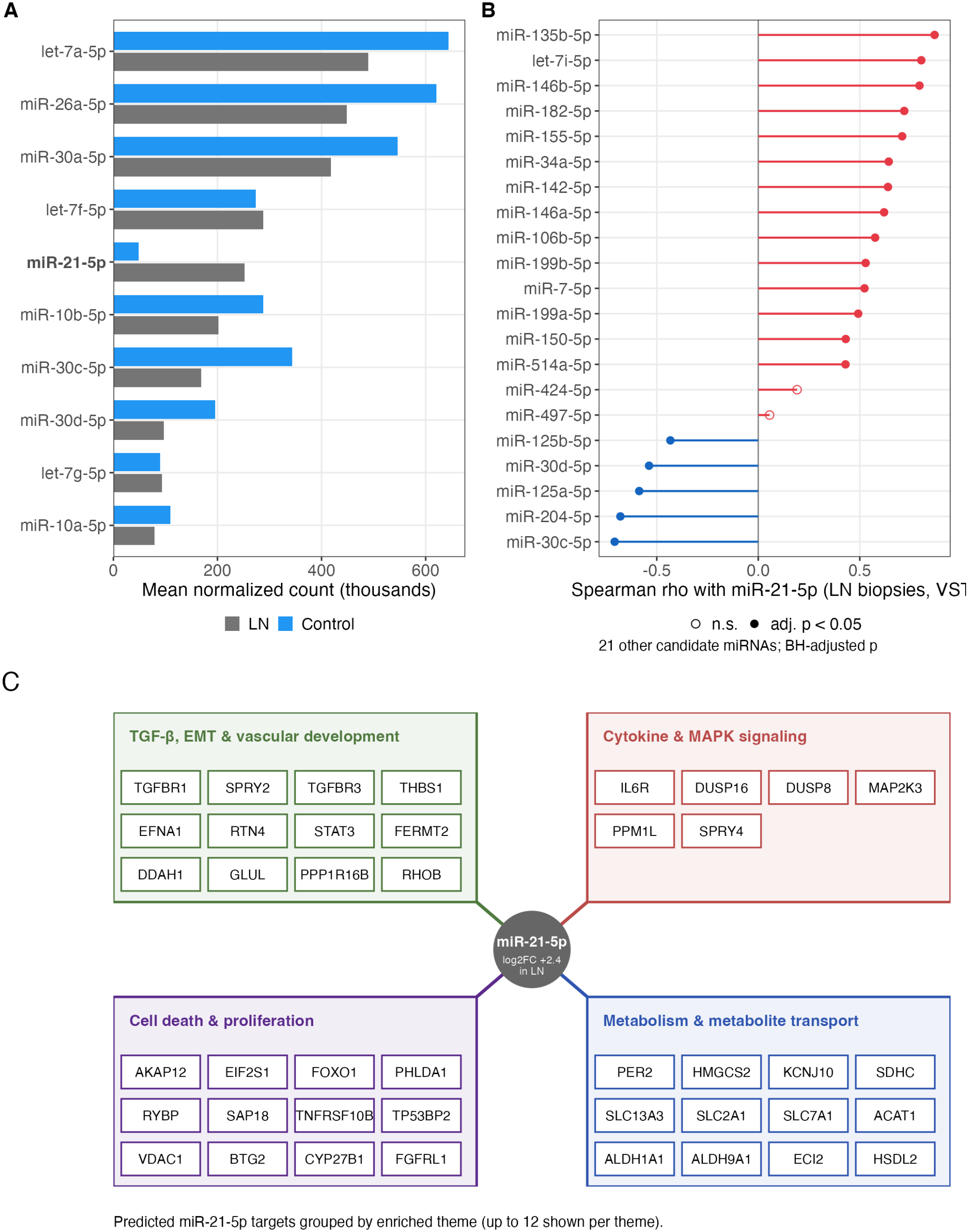
miR-21-5p is abundant in LN biopsies, correlates with most other candidate miRNAs, and has predicted targets enriched for TGF-β/EMT, signaling, cell death, and metabolic pathways. **(A)** The 10 most abundant miRNAs in LN biopsies (n = 94) vs control kidney (n = 31), by normalized counts. **(B)** Spearman correlation of miR-21-5p with the other 21 DE miRNAs across LN samples (red = positive, blue = negative; filled = BH-adjusted p<0.05). **(C)** Functional themes among the 101 miRhub-predicted miR-21-5p targets detected in RNA-seq. (GO biological process; BH q < 0.05; terms were grouped manually [see Supplementary Table 2]).

### Higher miR-21-5p tracks with loss of metabolic, transport, and TGF-β target genes in LN kidneys

To test whether higher miR-21-5p in LN biopsies is reflected in reduced expression of its targets, we examined the 101 predicted targets detected in the matched RNA-seq data. For each target, we modeled variance-stabilized (VST) expression as a function of miR-21-5p abundance (z-scored VST) and corrected for multiple testing using the Benjamini-Hochberg (BH) method. Sixteen of the 101 targets showed a significant inverse relationship with miR-21-5p (q < 0.05), whereas the remaining targets showed no significant association (Figure 5A). The strongest inversely associated targets were *GSTM3* (q = 2.5e-09), *HMGCS2* (q = 9.3e-09), *KCNJ10* (q = 7.4e-08), *PPM1L* (q = 7.2e-06), *SLC25A4* (q = 4.5e-05), and *LTBP1* (q = 0.00019) (Figure 5B). Expression plots for these six gene targets showed a significant decrease as miR-21-5p expression increased (Figure 5C). The inverse targets spanned metabolic and mitochondrial genes (*HMGCS2*, *SLC25A4*, *ACAT1*), ion and solute transport (*KCNJ10*, *SLC22A23*), TGF-β signaling (*LTBP1*), and phosphatase and stress-response regulators (*PPM1L*, *RCAN2*) (Figure 4C). Together, these data indicate that, within LN biopsies, higher miR-21-5p is directly associated with lower expression of a subset of its predicted targets involved in metabolism, transport, and TGF-β signaling.

**Figure 5.**
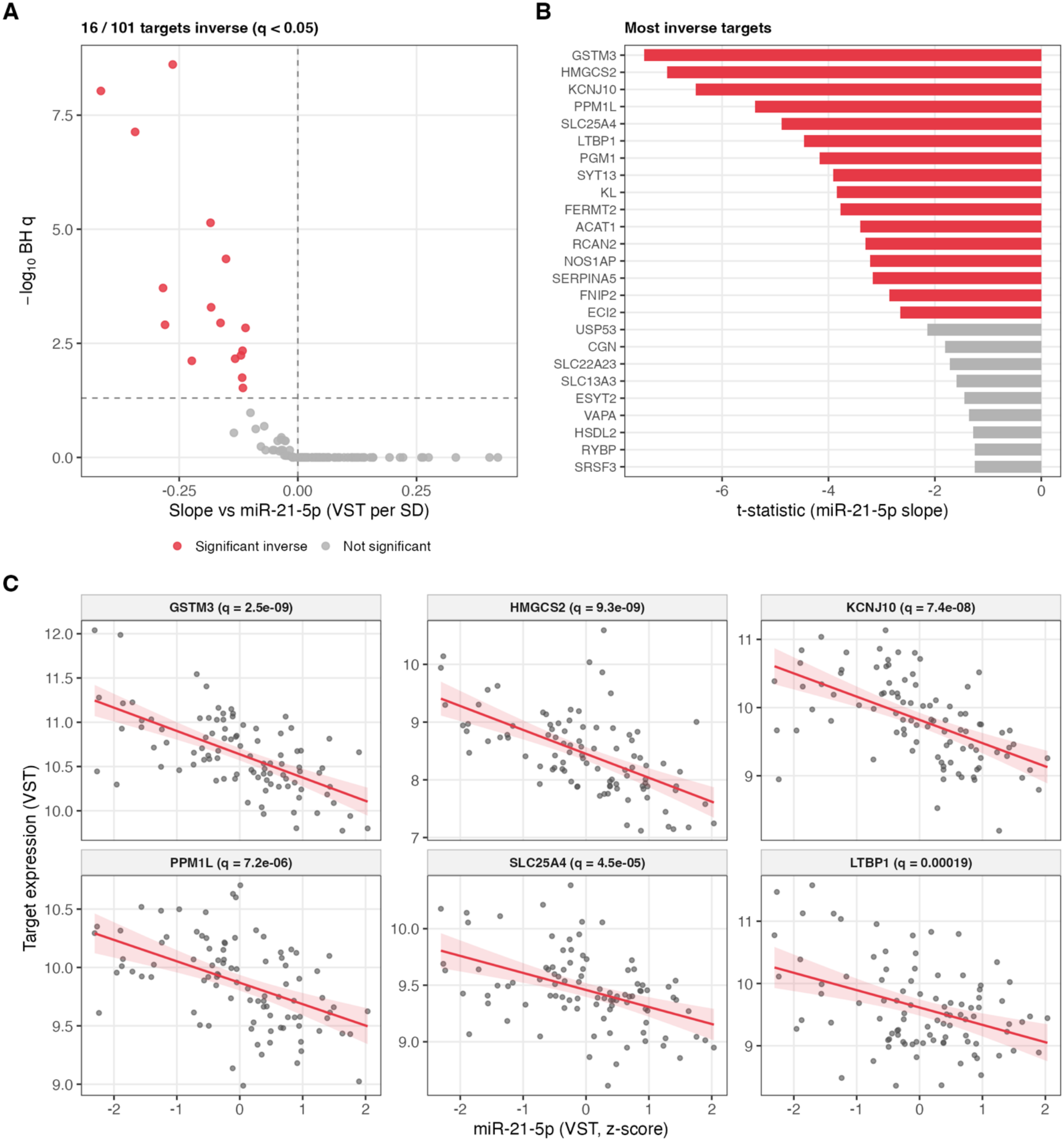
Predicted miR-21-5p targets are inversely associated with miR-21-5p abundance in lupus nephritis biopsies. **(A)** Volcano plot of the association between each of the 101 predicted miR-21-5p gene targets (miRhub) and miR-21-5p expression. The x-axis is the slope of target expression (VST) per 1 SD of miR-21-5p (VST). The y-axis is the Benjamini-Hochberg-adjusted p-value (−log10 q). Red points are targets with a significant inverse association (16/101, q < 0.05; horizontal dashed line), and grey points are not significant. The vertical dashed line marks a slope of zero. **(B)** The 25 targets with the strongest inverse associations, ranked by the t-statistic of the miR-21-5p slope. Red bars are q < 0.05. **(C)** Target expression (VST) against z-scored miR-21-5p (VST) for the six most significant targets. Lines show the linear fit with 95% confidence intervals, and each point is one biopsy.

### Kidney miR-125b-5p at diagnosis is associated with renal progression independent of chronicity and baseline function

Beyond individual gene target regulation, we asked whether the DE miRNAs carry prognostic information. To identify miRNAs associated with renal progression, we restricted analyses to the 87 LN biopsies with complete clinical follow-up, 36 of which progressed to a more severe disease state (ESRD, dialysis, transplant, or doubling of serum creatinine). We tested each of the 22 DE miRNAs with Firth logistic regression, unadjusted and adjusted for chronicity index and baseline creatinine (Supplemental Table 3). In unadjusted models, higher miR-125b-5p (OR 2.02 per SD, 95% CI 1.28– 3.38; p = 0.002, BH q = 0.043) and lower miR-424-5p (OR 0.52, 0.31–0.82; p = 0.005, q = 0.052) were associated with progression. After adjustment, miR-125b-5p (OR 2.01, 1.27–3.38; p = 0.003, q = 0.054; Figure 6A), miR-424-5p (OR 0.53, 0.30–0.86; p = 0.009) and miR-125a-5p (OR 1.61, 1.03–2.61; p = 0.035) were nominally associated, but only miR-125b-5p had a BH q near 0.05; no other miRNA reached q < 0.05 in either model. All other DE miRNAs were tested for continuous and histologic traits in Supplemental Figure 5-6.

**Figure 6.**
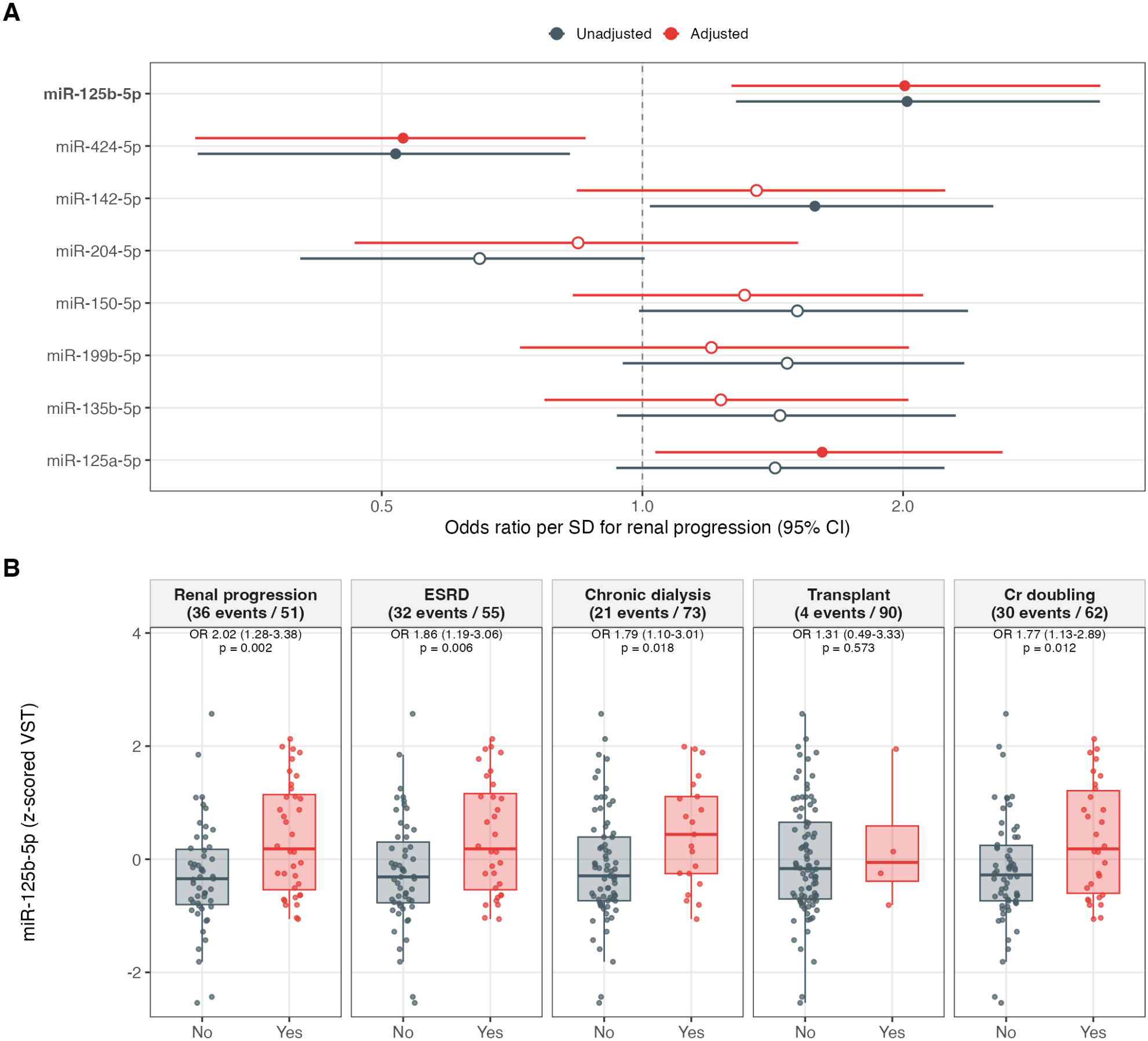
miR-125b-5p is associated with renal progression independent of chronicity and baseline creatinine. **(A)** Odds ratios per SD for the top 8 miRNAs, unadjusted (grey) and adjusted for chronicity and baseline creatinine (red); filled = p < 0.05. **(B)** Boxplots of miR-125b-5p (z-scored VST) in patients with vs without each outcome (composite renal progression, ESRD, chronic dialysis, kidney transplant, creatinine doubling); OR per SD and p-values from unadjusted logistic regression.

Consistent with its lower expression in LN than in control biopsies, its 83 predicted gene targets of the miR-125-5p family were among the genes upregulated in LN and enriched for interferon signaling and broader antiviral and immune-system pathways (Supplemental Figure 4B). Within LN, however, higher levels of miR-125b-5p marked renal progression: miR-125b was found to be significantly higher in patients with ESRD (p=0.006), chronic dialysis (p = 0.017), and creatinine doubling (p = 0.017), but not transplant, for which only four patients were available (Figure 6B). Together, these findings indicate that higher miR-125b-5p in LN identifies patients at greater risk of renal progression, independent of chronicity and baseline renal function.

## Discussion

This study provides, to our knowledge, the largest sequencing-based characterization of miRNAs in LN kidney tissue, and the first anchored to biopsies taken at diagnosis in an inception cohort with prospective renal outcomes. Three findings stand out. Kidney miRNA profiles mark the presence of LN robustly but largely transcend histologic class. miR-21-5p emerges as a candidate hub positioned to regulate inflammatory and fibrotic programs in the LN transcriptome. And miR-125b-5p at diagnosis is associated with later renal progression, independent of chronicity and baseline kidney function.

### A kidney-intrinsic view of miRNA dysregulation in lupus nephritis

Previous miRNA work in LN has been dominated by circulating and urinary studies, which have nominated many candidates with limited overlap between cohorts (10–19,41). Tissue studies have been few, small and discordant, ranging from 66 dysregulated miRNAs in five class II biopsies to no detectable difference between 11 LN and 11 control kidneys (20–22). By applying unbiased smRNA-seq to 125 biopsies, we observed a coherent and reproducible signature. Several of its members, including miR-21, miR-146a, miR-150 and miR-155, overlap with candidates reported in blood and urine (10–19). This concordance suggests that some fluid-based signals reflect events within the kidney, and it gives tissue-level grounding to markers previously studied only in biofluids.

The near-perfect separation of LN from control kidney should be interpreted in context. Diagnosis of LN is not the clinical problem, and controls differ from LN biopsies in many respects, including inflammatory cell content. The more informative observation is the converse: miRNA profiles separated proliferative, membranous and mixed lesions poorly. This mirrors our bulk RNA-seq analysis, in which leukocyte-mediated immunity and B-cell pathways dominated all classes without a class-specific signature. It suggests that shared immune and injury programs, rather than the glomerular pattern of immune-complex deposition, dominate the molecular state of the LN kidney at diagnosis. The few class-discriminating miRNAs, notably miR-146b-5p, which was higher in proliferative than membranous LN, are biologically plausible. miR-146b restrains TLR4 signaling through IRAK1 and TRAF6 in mesangial cells (42), and its higher expression in proliferative lesions may represent a compensatory brake on more intense innate activation. If confirmed, molecular features that cut across histologic class could complement the ISN/RPS classification rather than reproduce it.

### Association with prognosis

The most clinically relevant finding is the association between miR-125b-5p and renal progression. Among the 22 candidate miRNAs, higher miR-125b-5p had the strongest association with composite progression (OR 2.02 per SD; BH q = 0.043), and the estimate was essentially unchanged after adjustment for chronicity index and baseline creatinine (OR 2.01; q = 0.054). The association was consistent across ESRD, chronic dialysis and creatinine doubling, persisted after adjustment for chronicity index and baseline creatinine. Because it is independent of chronicity, miR-125b-5p may capture biology that precedes or parallels irreversible scarring rather than simply restating it. A notable feature is that miR-125b-5p was lower in LN than in control kidney, yet among patients with LN, higher levels predicted worse outcomes. This pattern argues that the miRNA’s prognostic information lies in variation within disease, which may reflect differences in cellular composition or in the state of resident kidney cells. Consistent with its lower expression in LN, its 83 predicted targets were upregulated in LN and enriched for interferon signaling and antiviral and immune-system pathways. In peripheral T cells from patients with SLE, reduced miR-125b correlates with nephritis and releases its targets ETS1 and STAT3 (8). The relationship between this immune-cell biology and the renal parenchymal signal we observe is not yet clear, and miR-125b-5p should be regarded as a candidate requiring replication, not a ready biomarker. Nonetheless, it shows that baseline molecular information from an archival biopsy can carry prognostic signal beyond what is currently captured at diagnosis.

### Toward cellular function

Integration with the paired transcriptome allowed us to move from association toward mechanism. miR-21-5p was strongly induced, among the most abundant miRNAs in LN tissue, and co-expressed with most other LN-associated miRNAs. Its predicted targets that were reduced in LN converged on pathways with clear relevance to disease. These include metabolic and mitochondrial genes (*HMGCS2, SLC25A4, ACAT1*), ion and solute transport (*KCNJ10, SLC22A23*), TGF-β signaling (*LTBP1*), and phosphatase and stress-response regulators (*PPM1L, RCAN2*). The predominance of metabolic and transport genes is notable, because miR-21 promotes interstitial fibrosis by silencing metabolic pathways in mouse models, and anti-miR-21 oligonucleotides slow progression of Alport nephropathy (9,43). Our data extend this evidence to human LN, in which miR-21 had previously been studied mainly in urinary exosomes (12,14). They are, however, specific and testable through perturbation of miR-21 in human tubular epithelial cells, podocytes or kidney organoids exposed to LN-relevant stimuli. Similarly, miR-142, miR-150 and miR-155 are expressed predominantly in hematopoietic cells (44). Their induction likely marks infiltrating lymphocytes and myeloid cells, but they may also shape the activation state of those cells within the kidney. miR-146a, which restrains type I interferon signaling (6), was induced alongside them, consistent with a negative-feedback response to the interferon-rich LN milieu (3).

## Limitations

Several limitations should be acknowledged. First, this is a single cohort, albeit large and well characterized, and the diagnostic and prognostic findings require validation in independent, ideally multi-ethnic, cohorts. Second, each patient contributed one biopsy at diagnosis. We could not track how miRNA expression changes with treatment, flare or remission, or whether these changes follow the course of disease. Serial sampling, which repeat biopsy rarely permits, will need noninvasive surrogates. Third, we did not co-characterize matched urine or serum. Whether miR-21-5p and miR-125b-5p measured in biofluids mirror their kidney expression is therefore unknown, and this is the critical step toward a noninvasive test. Fourth, bulk smRNA-seq averages signal across glomerular, tubular, interstitial and infiltrating immune compartments. It cannot assign a miRNA to its cell of origin or distinguish changes in expression from shifts in cell composition. Fifth, target predictions were not functionally validated, so the regulatory roles we propose remain to be tested. Finally, resolving miRNAs to specific cells is technically harder than for mRNA. Single-cell and spatial transcriptomic platforms now routinely map mRNAs in kidney tissue, but comparable tools for miRNAs are still emerging. Recent methods capture small RNAs spatially in FFPE sections (45), but they remain specialized, have not been applied to the kidney, and their sensitivity for individual miRNAs is not yet established. In the interim, targeted in situ hybridization for prioritized miRNAs, laser-capture microdissection of glomerular and tubulointerstitial compartments, and deconvolution against single-cell references (3) offer practical routes to cellular specificity.

## Conclusions

Archival FFPE biopsies from an LN inception cohort support integrated small RNA and transcriptome profiling. This approach reveals a kidney miRNA signature of LN, a candidate hub regulator in miR-21-5p, and a candidate prognostic marker in miR-125b-5p. Validation in independent cohorts, parallel measurement in urine and blood, longitudinal sampling and cell-resolved mapping will determine whether these miRNAs can inform risk stratification and serve as therapeutic targets in LN.

## Author Contributions

Data and sample acquisition were performed by SSB, VKD, CJP, SH, MS, KG, JCJ, and RJF. Experiments were carried out by MRS. Data analysis was performed by AJS, AA, VG, PS, and TSF. The study was conceptualized by SZS and SaZS, who also secured funding. The manuscript was written by AJS, SZS, and SaZS. All authors reviewed and approved the final manuscript.

## Acknowledgments

The authors would like to acknowledge the study participants for their contributions to advancing science, and all individuals living with lupus for their courage and determination. We would like to acknowledge Dr. Richard Loeser, Director of the UNC Thurston Arthritis Research Center, for his leadership and support, Shouli Zhu and Hannah Mitchell for their assistance with clinical data cleaning, and Becki Cleveland for support with case-control matching.

## Supplementary Material

The Supplementary Material for this article is provided as a separate file (Supplementary Figures 1–6, Supplementary Tables 1-3).

## Data Availability Statement

Sequencing datasets discussed here will be available through Gene Expression Omnibus (smRNA-seq) and dbGap (RNA-seq).

