## Supplemental Figures and Tables for "Integrative small RNA and transcriptomic profiling of formalin-fixed paraffin-embedded kidney biopsies from a lupus nephritis inception cohort reveals diagnostic and prognostic microRNA signatures"

### 1 Supplementary Figures

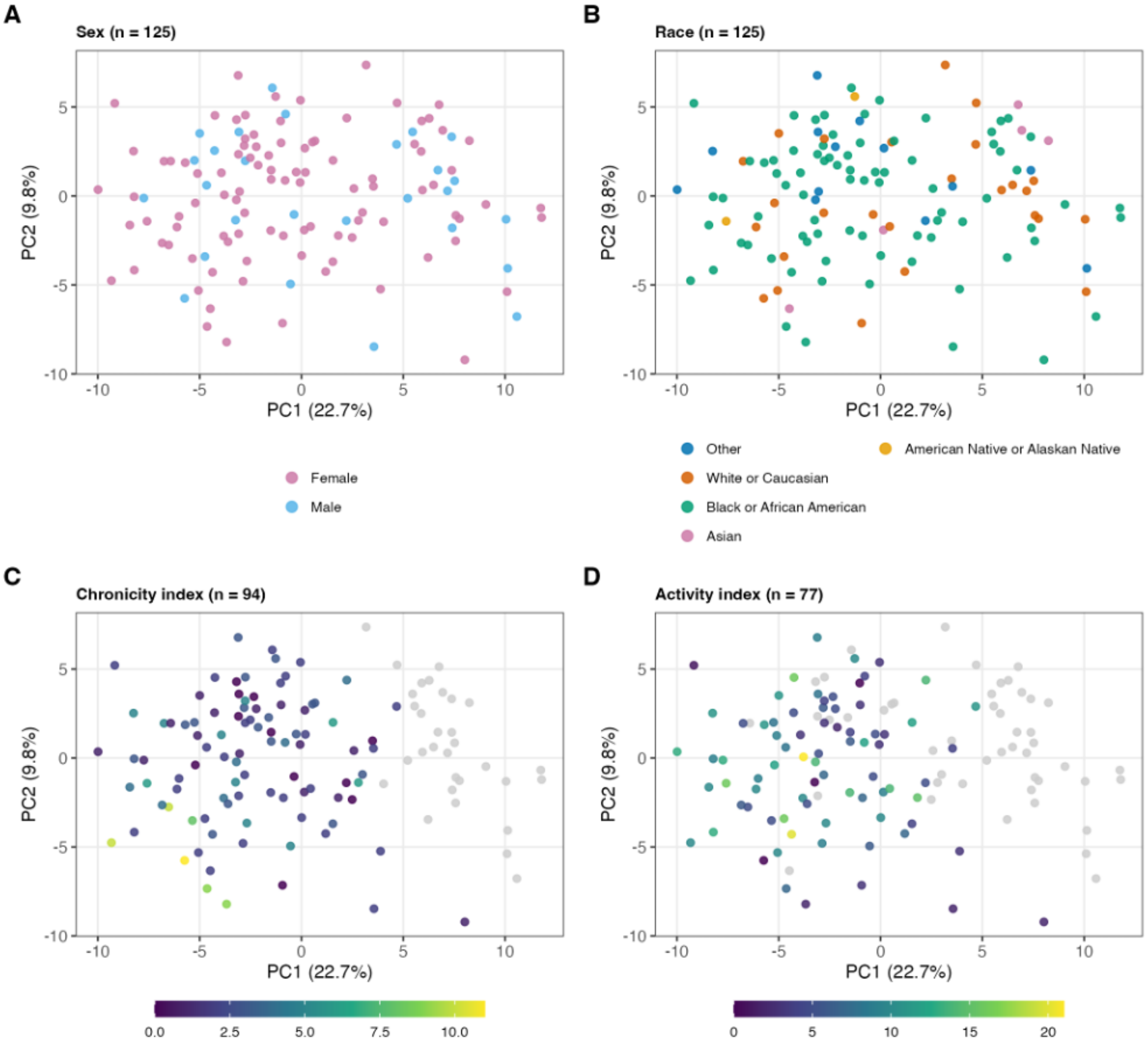



**Supplementary Figure 1. Principal component analysis of miRNA expression across lupus nephritis (LN) classes and controls overlaid with clinical and demographic covariates.** PCA of [normalized, variance-stabilized] miRNA expression from all kidney biopsies, shown as PC1 vs PC2. Each point is one sample, and the axis labels give the percent variance explained by each component. Panels are colored by (**A**) sex **(B),** race **(C)** chronicity index, and **(D)** activity index. Categorical covariates **(A,B)** use discrete colors, while numeric variables **(C,D)** use a continuous color scale. Gray points indicate NA values.

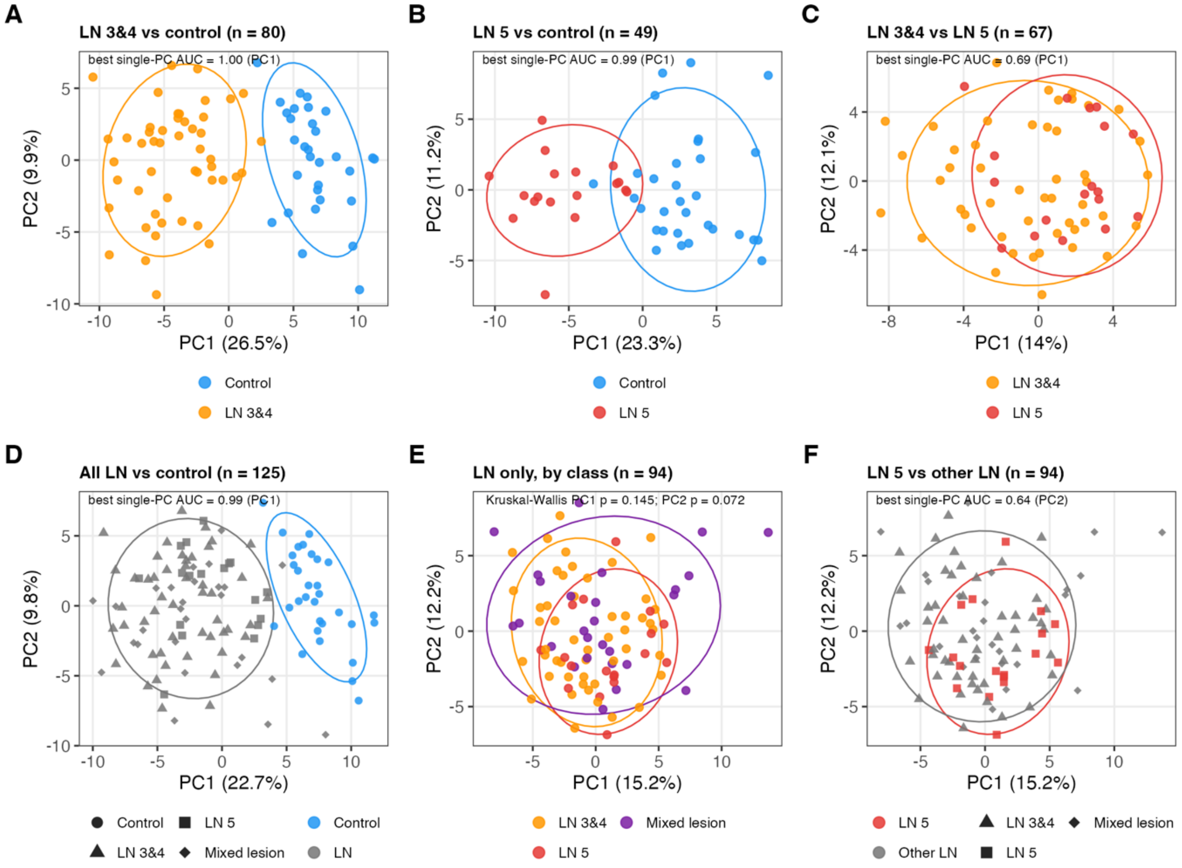


**Supplementary Figure 2. Principal component analysis of miRNA expression across lupus nephritis (LN) classes and controls.** PCA of [normalized, variance-stabilized] miRNA expression in kidney biopsies. **(A)** LN class 3&4 versus control (n = 80). **(B)** LN class 5 versus control (n = 49). **(C)** LN class 3&4 versus LN class 5 (n = 67). **(D)** All LN versus control (n = 125); point shape indicates histologic class (circle, control; triangle, LN 3&4; square, LN 5; diamond, mixed lesion) and color indicates control (blue) or LN (gray). **(E)** LN biopsies only, colored by class (LN 3&4, LN 5, mixed lesion; n = 94). **(F)** LN class 5 versus all other LN biopsies (n = 94); color indicates LN 5 (red) or other LN (gray), and shape indicates class as in D. Each point is one biopsy, and axes show the percentage of variance explained by each PC. Ellipses show [95%] confidence ellipses for each group. The annotation in each panel reports the best-separating single PC by area under the ROC curve (AUC) for two-group comparisons **(A–D, F)**, or the Kruskal–Wallis p value for PC1 and PC2 for the three-class comparison **(E)**.

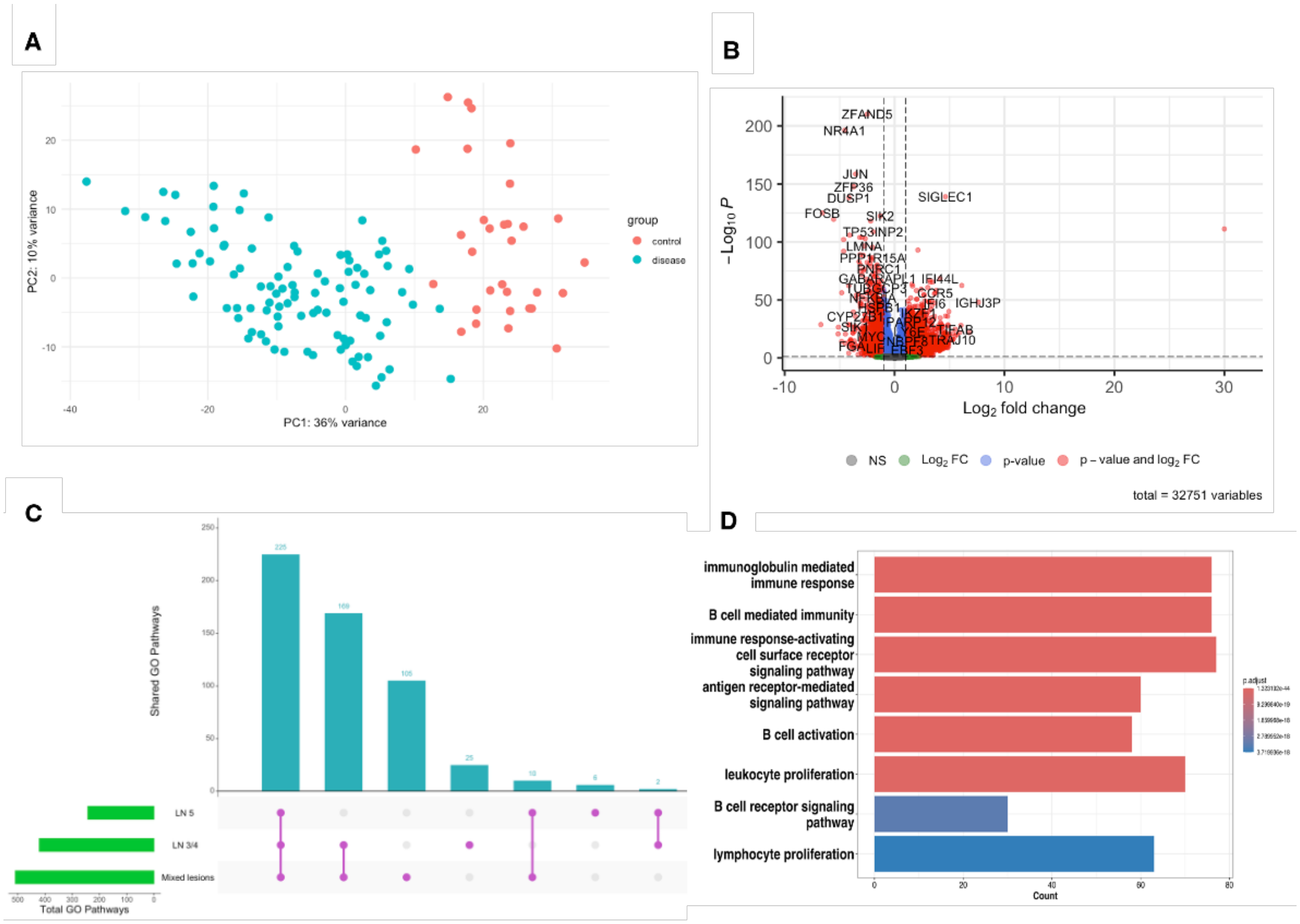


**Supplementary Figure 3. Transcriptional and pathway-level differences between lupus nephritis (LN) and control samples. (A)** PCA of gene expression profiles, with samples colored by group (control, red; disease, teal). PC1 and PC2 explain 36% and 10% of the variance, respectively. **(B)** Volcano plot showing 13,778 differentially expressed genes in LN relative to controls (32,751 genes tested). Dashed lines indicate significance and fold-change thresholds; genes are colored by whether they pass neither (NS, gray), fold change only (green), p-value only (blue), or both (red). Top genes are labeled.**(C)** UpSet plot of shared enriched GO pathways across LN class V (LN 5), LN class 3/4, and mixed lesions. Vertical bars show the number of pathways shared among the connected groups; green bars show total enriched pathways per group. **(D)** Top enriched GO biological process terms among DE genes, dominated by B cell and immunoglobulin-mediated immune responses. Bar length indicates gene count; color indicates adjusted p value.

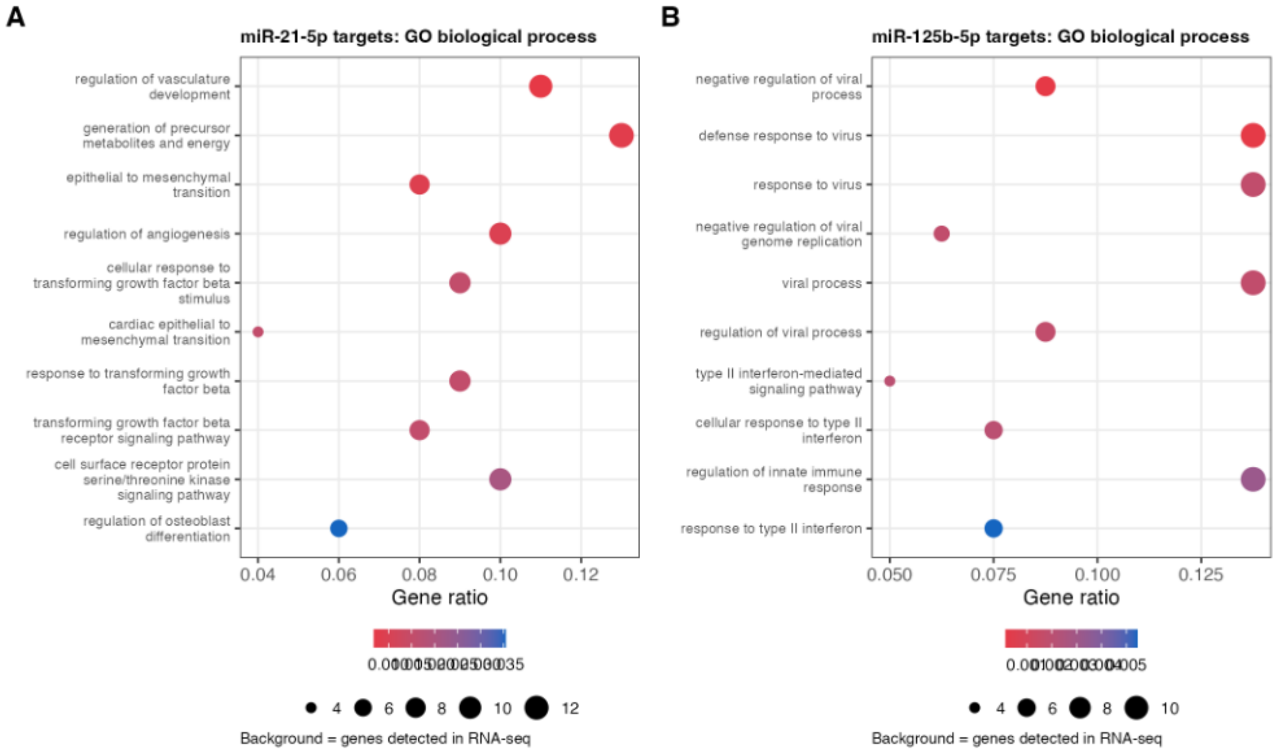



**Supplemental Figure 4. GO biological process enrichment of predicted miRNA targets.** Top 10 enriched GO biological process terms (BH-adjusted $p < 0.05$) for the predicted targets of (**A**) miR-21-5p (101 genes) and (**B**) miR-125b-5p (83 genes) that were detected in RNA-seq. Gene ratio is the fraction of targets annotated to each term. Dot size shows the number of target genes in the term, and color shows the adjusted p-value. The background was all genes detected in RNA-seq.

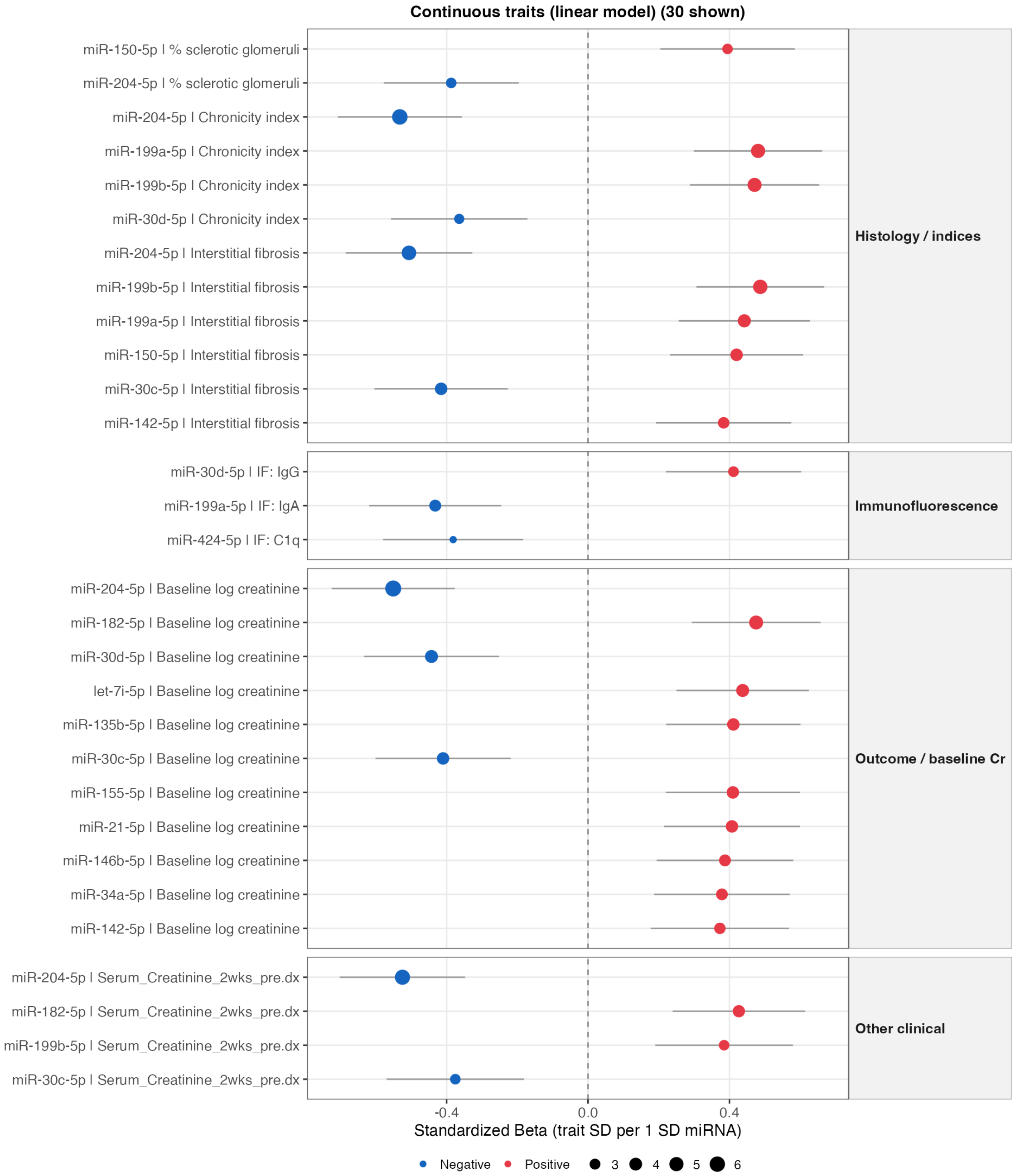


**Supplementary Figure 5. Associations between LN-differentially expressed miRNAs and continuous clinical and histologic traits in lupus nephritis biopsies.** Forest plot of the top 30 significant miRNA–trait associations (BH-adjusted $p < 0.05$) from linear models fit in LN kidney biopsies only ($n = 95$). For each miRNA–trait pair, the trait was regressed on z-scored miRNA expression (trait ~ miRNA). Points show the standardized beta coefficient (change in trait, in trait SD units, per 1 SD increase in miRNA expression). Whiskers show 95% confidence intervals. Red points indicate positive associations, and blue points indicate negative associations. Point size scales with −log10(adjusted p). P values were adjusted by the Benjamini–Hochberg method across 22 DE miRNAs from LN vs controls.

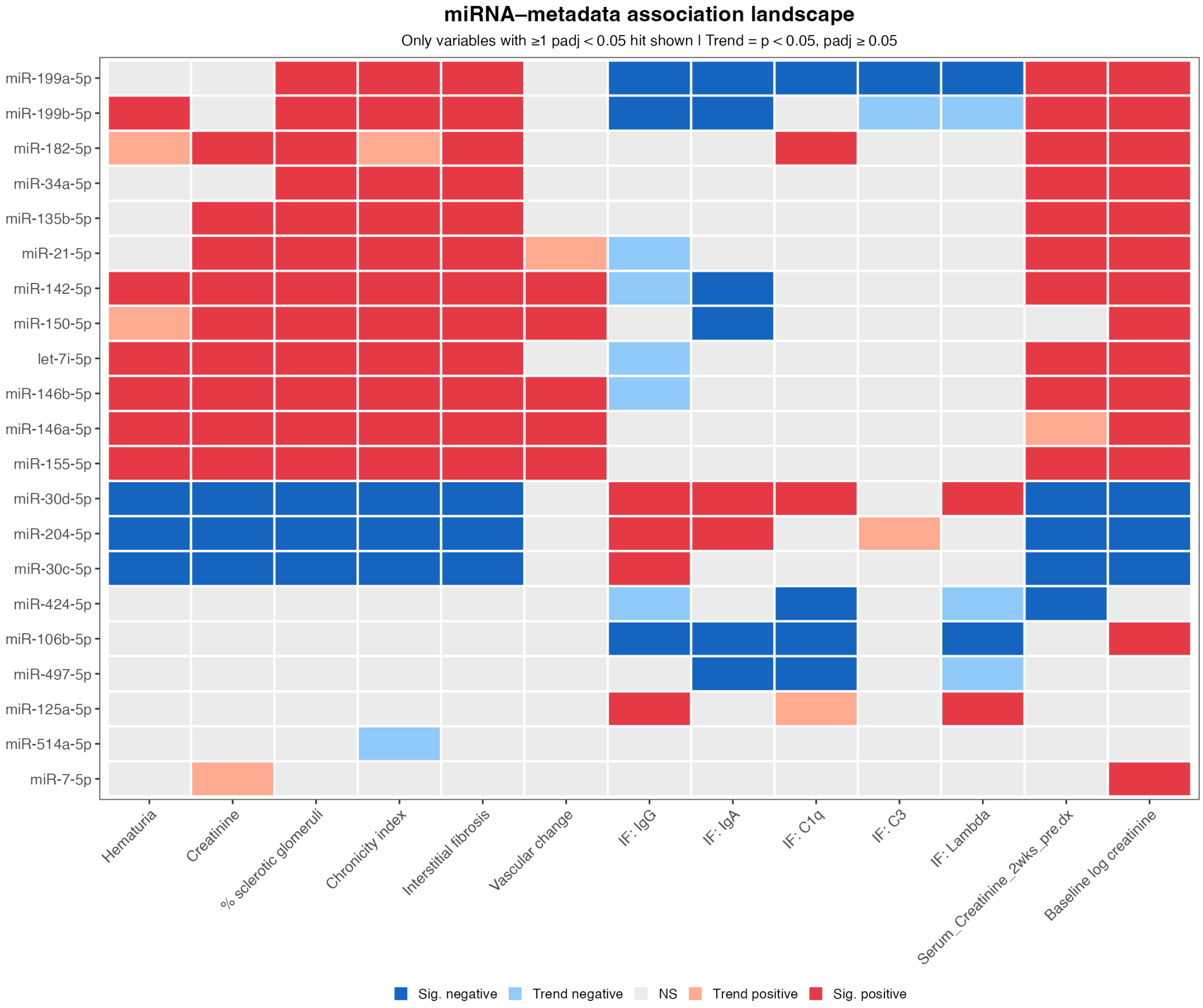


**Supplementary Figure 6. Landscape of associations between miRNA expression and clinical and histologic metadata in lupus nephritis biopsies.** Heatmap of associations between [22 LN-differentially expressed] miRNAs (rows) and clinical, histologic, and immunofluorescence variables (columns), tested within LN biopsies only ($n = 95$). Each tile summarizes one miRNA–variable pair from a model of the variable on z-scored miRNA expression: linear regression for continuous and ordinal variables, and logistic regression for binary variables. Dark red and dark blue indicate significant positive and negative associations (BH-adjusted $p < 0.05$). Light red and light blue indicate nominal trends (unadjusted $p < 0.05$, adjusted $p \geq 0.05$). Gray indicates no association (NS). P values were adjusted by the Benjamini–Hochberg method across miRNAs within each variable. Only variables with at least one significant (adjusted $p < 0.05$) miRNA association are shown.

**Supplemental Table 1.** Effect sizes of class-associated miRNA differences before and after adjustment for chronicity index, baseline creatinine, or percent sclerotic glomeruli.

| Contrast | Adjusted for | log2FC (unadjusted → adjusted) | Change in magnitude | Adjusted p |
| --- | --- | --- | --- | --- |
| **miR-146b-5p, LN 5 vs LN 3&4 + ML** | chronicity | -0.71 → -0.63 | -12% | 0.00074 |
| | baseline creatinine | -0.71 → -0.49 | -31% | 0.0088 |
| | % sclerotic glomeruli | -0.71 → -0.65 | -8% | 0.00031 |
| **miR-155-5p, ML vs LN 3&4 + LN 5** | chronicity | 0.69 → 0.51 | -26% | 0.011 |
| | baseline creatinine | 0.69 → 0.57 | -17% | 0.0029 |
| | % sclerotic glomeruli | 0.69 → 0.54 | -22% | 0.0063 |
| **miR-150-5p, ML vs LN 3&4 + LN 5** | chronicity | 1.12 → 0.92 | -18% | 0.00031 |
| | baseline creatinine | 1.12 → 1.00 | -11% | 0.000098 |
| | % sclerotic glomeruli | 1.12 → 0.97 | -13% | 0.000095 |

**Supplemental Table 2.** Enriched functional terms among predicted miR-21-5p targets.

| Theme | Term | BH q | Genes (n) | Genes |
| --- | --- | --- | --- | --- |
| TGF-β, EMT & vascular development | Regulation of vasculature development | 0.011 | 11 | DDAH1, EFNA1, GLUL, PPP1R16B, RHOB, RTN4, SPRY2, STAT3, TGFBR1, THBS1, TNFAIP3 |
| TGF-β, EMT & vascular development | Angiogenesis | 0.011 | 14 | APOLD1, DDAH1, EFNA1, GLUL, JMJD6, PPP1R16B, RHOB, RTN4, SPRY2, STAT3, TGFBR1, TGFBR3, THBS1, TNFAIP3 |
| TGF-β, EMT & vascular development | Blood vessel development | 0.011 | 16 | APOLD1, DDAH1, EFNA1, FOXO1, GLUL, IL6R, JMJD6, PPP1R16B, RHOB, RTN4, SPRY2, STAT3, TGFBR1, TGFBR3, THBS1, TNFAIP3 |
| TGF-β, EMT & vascular development | Cardiac epithelial to mesenchymal transition | 0.011 | 4 | EFNA1, RTN4, TGFBR1, TGFBR3 |
| TGF-β, EMT & vascular development | Epithelial to mesenchymal transition | 0.011 | 8 | EFNA1, FERMT2, RTN4, SOX9, SPRY2, TGFBR1, TGFBR3, WWTR1 |
| TGF-β, EMT & vascular development | Regulation of angiogenesis | 0.011 | 10 | DDAH1, EFNA1, GLUL, PPP1R16B, RHOB, RTN4, SPRY2, STAT3, THBS1, TNFAIP3 |
| TGF-β, EMT & vascular development | Cellular response to transforming growth factor beta stimulus | 0.012 | 9 | FERMT2, LTBP1, SKI, SOX9, SPRY2, STAT3, TGFBR1, TGFBR3, THBS1 |
| TGF-β, EMT & vascular development | Transforming growth factor beta receptor signaling pathway | 0.012 | 8 | FERMT2, LTBP1, SKI, SPRY2, STAT3, TGFBR1, TGFBR3, THBS1 |
| TGF-β, EMT & vascular development | Vasculature development | 0.012 | 16 | APOLD1, DDAH1, EFNA1, FOXO1, GLUL, IL6R, JMJD6, PPP1R16B, RHOB, RTN4, SPRY2, STAT3, TGFBR1, TGFBR3, THBS1, TNFAIP3 |
| TGF-β, EMT & vascular development | Cell surface receptor protein serine/threonine kinase signaling pathway | 0.014 | 10 | FERMT2, LTBP1, PPM1L, SKI, SPRY2, STAT3, TGFBR1, TGFBR3, THBS1, WWTR1 |
| TGF-β, EMT & vascular development | Response to transforming growth factor beta | 0.014 | 9 | FERMT2, LTBP1, SKI, SOX9, SPRY2, STAT3, TGFBR1, TGFBR3, THBS1 |
| TGF-β, EMT & vascular development | Blood vessel morphogenesis | 0.015 | 14 | APOLD1, DDAH1, EFNA1, GLUL, JMJD6, PPP1R16B, RHOB, RTN4, SPRY2, STAT3, TGFBR1, TGFBR3, THBS1, TNFAIP3 |
| TGF-β, EMT & vascular development | Tube morphogenesis | 0.028 | 16 | APOLD1, DDAH1, EFNA1, GLUL, JMJD6, PPP1R16B, RHOB, RTN4, SKI, SOX9, SPRY2, STAT3, TGFBR1, TGFBR3, THBS1, TNFAIP3 |
| TGF-β, EMT & vascular development | Mesenchymal cell differentiation | 0.029 | 8 | EFNA1, FERMT2, RTN4, SOX9, SPRY2, TGFBR1, TGFBR3, WWTR1 |
| TGF-β, EMT & vascular development | Sprouting angiogenesis | 0.029 | 6 | GLUL, JMJD6, PPP1R16B, RTN4, TGFBR3, THBS1 |
| TGF-β, EMT & vascular development | Regulation of extracellular matrix assembly | 0.031 | 3 | SOX9, TGFBR1, TGFBR3 |
| TGF-β, EMT & vascular development | Negative regulation of vascular permeability | 0.037 | 3 | AKAP12, DDAH1, FERMT2 |
| TGF-β, EMT & vascular development | Regulation of epithelial to mesenchymal transition | 0.042 | 5 | EFNA1, FERMT2, SPRY2, TGFBR1, WWTR1 |
| TGF-β, EMT & vascular development | Mesenchyme development | 0.044 | 8 | EFNA1, FERMT2, RTN4, SOX9, SPRY2, TGFBR1, TGFBR3, WWTR1 |
| TGF-β, EMT & vascular development | Transforming growth factor beta receptor superfamily signaling pathway | 0.048 | 8 | FERMT2, LTBP1, SKI, SPRY2, STAT3, TGFBR1, TGFBR3, THBS1 |
| Cytokine & MAPK signaling | MAPK cascade | 0.028 | 15 | AKAP12, DUSP16, DUSP8, EFNA1, FERMT2, FOXO1, IL6R, KL, MAP2K3, PPM1L, PPP1CB, SOX9, SPRY2, SPRY4, THBS1 |
| Cytokine & MAPK signaling | Interleukin-6-mediated signaling pathway | 0.044 | 3 | IL6R, IL6ST, STAT3 |
| Cell death & proliferation | Negative regulation of cell population proliferation | 0.030 | 14 | BTG2, CYP27B1, DDAH1, FGFRL1, KLF9, PER2, SKI, SOX9, SPRY2, STAT3, TGFBR1, TGFBR3, THBS1, TNFAIP3 |
| Cell death & proliferation | Positive regulation of apoptotic process | 0.041 | 12 | AKAP12, EIF2S1, FOXO1, PHLDA1, RHOB, RYBP, SAP18, TGFBR1, THBS1, TNFRSF10B, TP53BP2, VDAC1 |
| Cell death & proliferation | Positive regulation of cell population proliferation | 0.041 | 15 | FERMT2, IL6R, IL6ST, LIFR, PPP1R16B, PRDX3, RTN4, SLC7A1, SOX9, STAT3, TGFBR1, TGFBR3, THBS1, TNFAIP3, WWTR1 |
| Cell death & proliferation | Positive regulation of programmed cell death | 0.044 | 12 | AKAP12, EIF2S1, FOXO1, PHLDA1, RHOB, RYBP, SAP18, TGFBR1, THBS1, TNFRSF10B, TP53BP2, VDAC1 |
| Metabolism & metabolite transport | Generation of precursor metabolites and energy | 0.016 | 13 | ACAT1, HMGCS2, IL6ST, KL, PER2, PFKFB2, PGM1, PPP1CB, SDHC, SLC25A4, STAT3, UQCRB, UQCRQ |
| Metabolism & metabolite transport | Fatty acid metabolism | 0.019 | 10 | ALDH1A1, ALDH9A1, ECI2, GLUL, HMGCS2, HSDL2, MAOA, RETSAT, S100A10, SDHC |
| Metabolism & metabolite transport | Carboxylic acid transmembrane transport | 0.044 | 6 | KCNJ10, PER2, SLC13A3, SLC2A1, SLC7A1, THBS1 |
| Metabolism & metabolite transport | Organic acid transmembrane transport | 0.047 | 6 | KCNJ10, PER2, SLC13A3, SLC2A1, SLC7A1, THBS1 |

**Supplemental Table 3.** Statistically significant microRNAs tested against renal outcomes with adjusted Firth regression.

| miRNA | OR | lo | hi | p |
| --- | --- | --- | --- | --- |
| **hsa-miR-125b-5p** | 2.00885953 | 1.26737279 | 3.37898839 | 0.00247455 |
| **hsa-miR-424-5p** | 0.52921547 | 0.30441806 | 0.85972233 | 0.00906581 |
| **hsa-miR-125a-5p** | 1.61283979 | 1.03481885 | 2.60598895 | 0.03452977 |
